# Insights into the production of human Solute Carrier (SLC) proteins through a systematic expression and purification screen

**DOI:** 10.64898/2026.12.23.775313

**Authors:** Leela Shrestha, Tina Bohstedt, Andreea Scacioc, Alejandra Fernandez-Cid, Patrizia Abrusci, Dong Wang, Eleanor P. Williams, Adam Evans, Gavin McKinley, Nanki K. Singh, Shubhashish M.M. Mukhopadhyay, Rod Chalk, Abilasha Balakrishnan, Huanyu Li, Sagar Raturi, Gamma Chi, Lucas Martins Ferreira, Brian D. Marsden, Elisabeth P. Carpenter, Nicola A. Burgess-Brown, Katharina L. Duerr, Alvaro Ingles-Prieto, Giulio Superti-Furga, David B. Sauer

## Abstract

Purification of human Solute Carrier (SLC) proteins is central to their *in vitro* study using biochemical, biophysical, and structural techniques. While individual SLCs have been optimized for overexpression through changes in the coding sequence, construct, or expression conditions, large-scale expression studies are needed to identify general features for optimizing protein yield. In this study, we have carried out high-throughput expression-purification studies on 406 codon-optimized SLC genes. From this, we identified 24 features that correlate with the yield of purified protein, providing a starting point for rational construct optimization of SLCs and other membrane proteins.

## Introduction

Purified protein is central to its *in vitro* study using biochemical, biophysical, and structural techniques. Further, this pure protein is essential to generating and validating target-specific tools such as high-affinity antibodies and nanobodies ^1^, or target engagement assays with candidate chemical probes and drugs ^2^. Therefore, numerous tools and techniques have been developed to express desired proteins at milligram scale. For mammalian proteins, these methods include extracting the target from native tissues ^3,4^, or tissue culture where the target is overexpressed via a viral promoter after stable integration ^5,6^, transient transfection ^7^, or viral transduction ^8^. Alternatively, the protein can be expressed by heterologous expression systems using bacteria, yeast, or insect cell culture ^9^, or cell-free translation ^10^, though protein quality can vary with the expression system ^11^.

Among the human proteins being pursued as drug targets, the Solute Carrier (SLC) superfamily is increasingly recognized for the association of mutations in these genes with disease, or as targets for therapeutics or therapeutic delivery ^12^. However, SLCs present particular challenges for *in vitro* study, as these proteins are natively embedded in the lipid bilayers of the cell’s organelles or plasma membrane. Furthermore, these proteins must be inserted into the membrane by limited cellular machinery and undergo post-translational modifications, such as glycosylation, that are often critical to the protein’s function ^13^. Various technologies have been proposed to overcome these challenges ^14^, including translationally silent changes to the nucleotide coding sequence ^15–17^, tags for heterologous expression ^18^, mutations and truncations to increase target stability ^19–22^ or retarget the protein to a different organelle ^23^, identifying orthologs more amenable to study ^24,25^, and improved solubilization systems ^26–28^.

The increasing number of membrane protein structures demonstrates the success of these new methods and technologies in the production and purification of human membrane proteins ^29^. Nevertheless, the case-by-case application of these methods to each target has limited our ability to extract generalizable insights into characteristics of solute carriers that affect yield. While high-throughput expression trials for bacterial membrane proteins ^30,31^ and individual human transporters ^32^ have provided key insights into the expression of membrane proteins ^33,34^, to our knowledge, no systematic expression analysis exists for human membrane proteins.

To fill this gap in our knowledge of human membrane transporter expression and purification, we have conducted a systematic expression-purification test of nearly all human solute carriers ^35^ and target features that affect protein yield. This provides guidance for selecting and optimizing both target and expression system in the large-scale production of human membrane proteins.

## Results

### Expression screen

In order to generate a rich dataset of systematically tested solute carrier expression, we first cloned 406 codon-optimized SLC genes into a BacMam expression vector ^8^ with a CMV A intron, WPRE enhancer, and VSV-G elements and encoding a C-terminal 3C protease site, enhanced green fluorescent protein, TwinStrep, 10x Histidine tag. BacMam virus was then generated using standard methods, with protein expressed in Expi293F cells, solubilized in a 10:1 molar ratio of *n*-dodecyl-β-D-maltoside (DDM) and Cholesteryl Hemisuccinate (CHS), and purified using Strep-Tactin XT resin as previously described ^35,36^. Ultimately, SLC yield in the elution fraction was scored as High, Medium, Low, and None for 116, 69, 60, and 161 targets, respectively, as evaluated by protein production experts using Coomassie-stained SDS-PAGE to provide a semi-quantitative score of protein yield (Fig. 1A).

**Figure 1.**
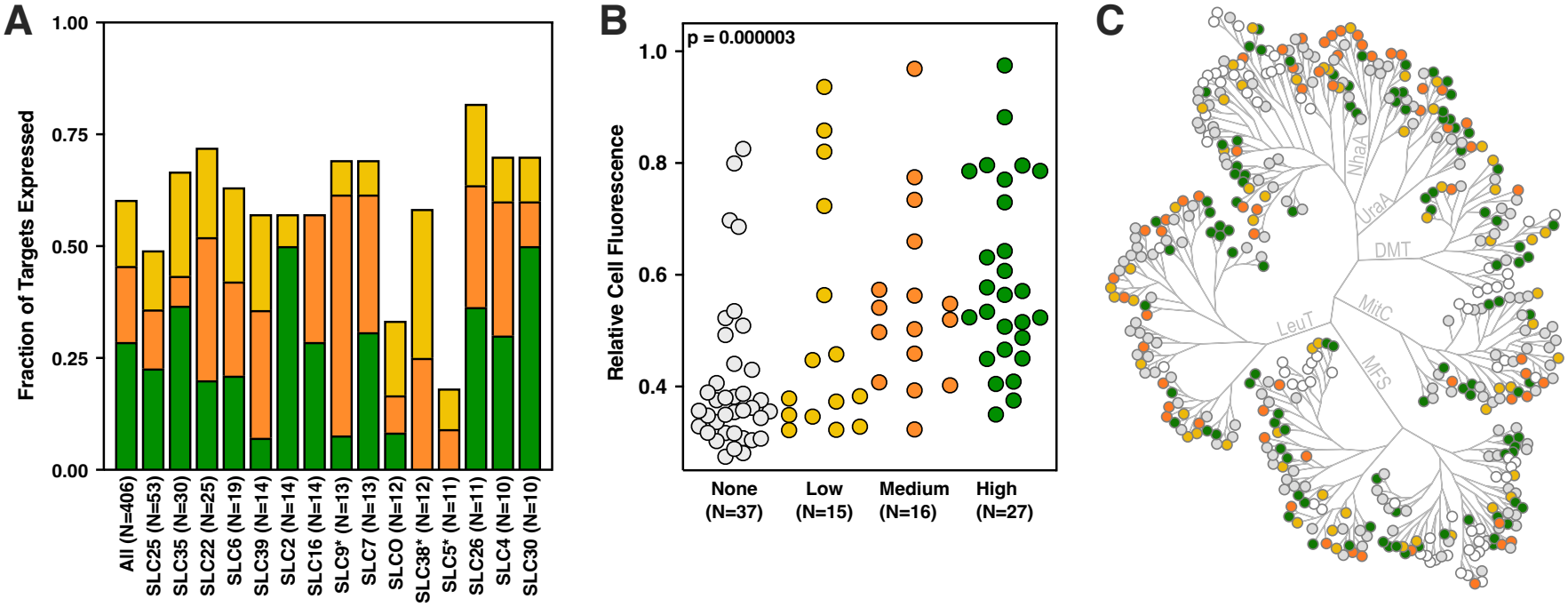
Expression-purification trial of 406 solute carriers. A) Expression of SLCs for the 15 most populous families. Within each family, SLCs are colored by expression scores High, Medium, and Low, colored in green, orange, and yellow, respectively. B) Correlation between in-cell fluorescence and expression class. C) Expression mapped onto a structure-based dendrogram of solute carriers ^37^, coloring SLCs with expression scores of None in grey.

While our screen focused on yield after affinity purification, we realized that proteins might be highly expressed in Expi293F cells but not retained on the Strep-Tactin resin. We therefore compared SDS-PAGE yield with in-cell fluorescence of the EGFP tag for a subset of 95 targets. The strong correlation between in-cell expression and purification yield indicates that our purification strategy generally recovers the expressed SLC (Fig. 1B), mitigating the risk of false negatives.

Notably, target expression varied by SLC family, with expression significantly different for the SLC5, SLC9, and SLC38 families (Fig. 1A), and the Guild to Pharmacology family 181 that are synonymous with the SLC9s (Fig. S1A). Nevertheless, structural homology appears to be uncorrelated with similar expression (Fig. 1C). We therefore set out to extract from this dataset the SLC’s sequence and structural features that affect target yield.

### Standard methods are biased by historically characterized targets

Immediately, we recognized that our expression and purification protocols are built upon validated methods in the literature for detergent-based protein solubilization and TwinStrep tag-based affinity purification and consequently might be most suitable for these or similar targets. Therefore, we compared our SLC yield to proxies for the past study of each target, finding a correlation between our yield and the sequence similarity to a homologous structure in the Protein Data Bank (PDB), the number of publications, or the earliest publication date for each target (Fig. 2A-C). However, a lack of correlation between yield and the strength of disease associations (Fig. 2D), or the number or efficacy of SLC-targeting compounds (Fig. 2E-F), indicate that medical relevance or pharmacological targeting are not determining factors in target yield. This suggests that methods for SLC expression and purification have been optimized in response to historical interest in a target, and for quantities and conditions suitable for structure determination.

**Figure 2.**
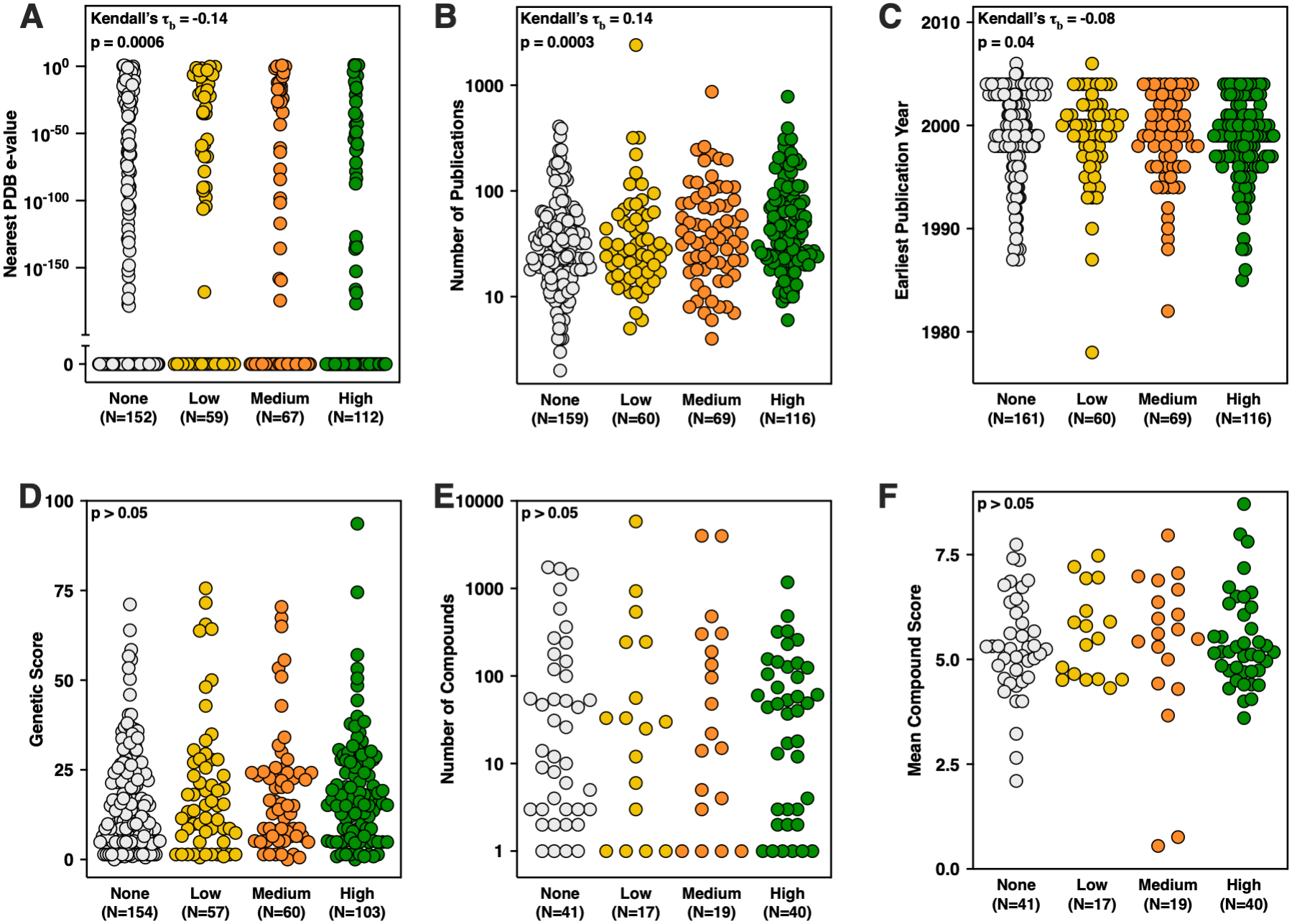
Solute carrier expression depends upon prior interest in the target. A) E-value of the nearest structure in the PDB, organized by expression class. Expression yield compared against the (B) number of publications or (C) earliest publication date for each target. D) Score for the genetic association of each solute carrier with disease versus yield. E) Number and (F) score of compounds targeting each SLC versus yield.

### Expression is affected by the SLC’s primary and secondary structure

As our method gave varying yields across the SLC superfamily, we next sought to understand how the proteins’ primary and secondary structures affected our method’s success. Furthermore, identifying these features has proven valuable in designing algorithms to predict the best-expressing protein among a set of orthologs ^33,34^ or engineering mutations to a target of interest ^21,38–40^. We therefore analyzed the SLC sequences using the IMProve ^34^ feature set, optimized for bacterial expression, as a starting point for identifying similar features that govern human membrane protein expression.

Notably, several IMProve features correlated with SLC yield, including a direct correlation with the absolute and relative length of the C-terminus (Fig. 3A&B) and the relative length of the longest cytoplasmic loop (Fig. 3C). Furthermore, yield directly correlated with the number and relative number of negative residues in the cytoplasmic loops (Fig. 3D&E). This extends upon previous observations that the positive-inside rule does not correlate with protein expression ^34,41^. Furthermore, our protein yield was anti-correlated with minimum hydrophobicity (Fig. 3F). Notably, both hydrophobicity and loop charge have previously been shown to directly relate to membrane protein insertion and stability ^42–45^, suggesting our over-expression yield may relate to protein folding or stability.

**Figure 3.**
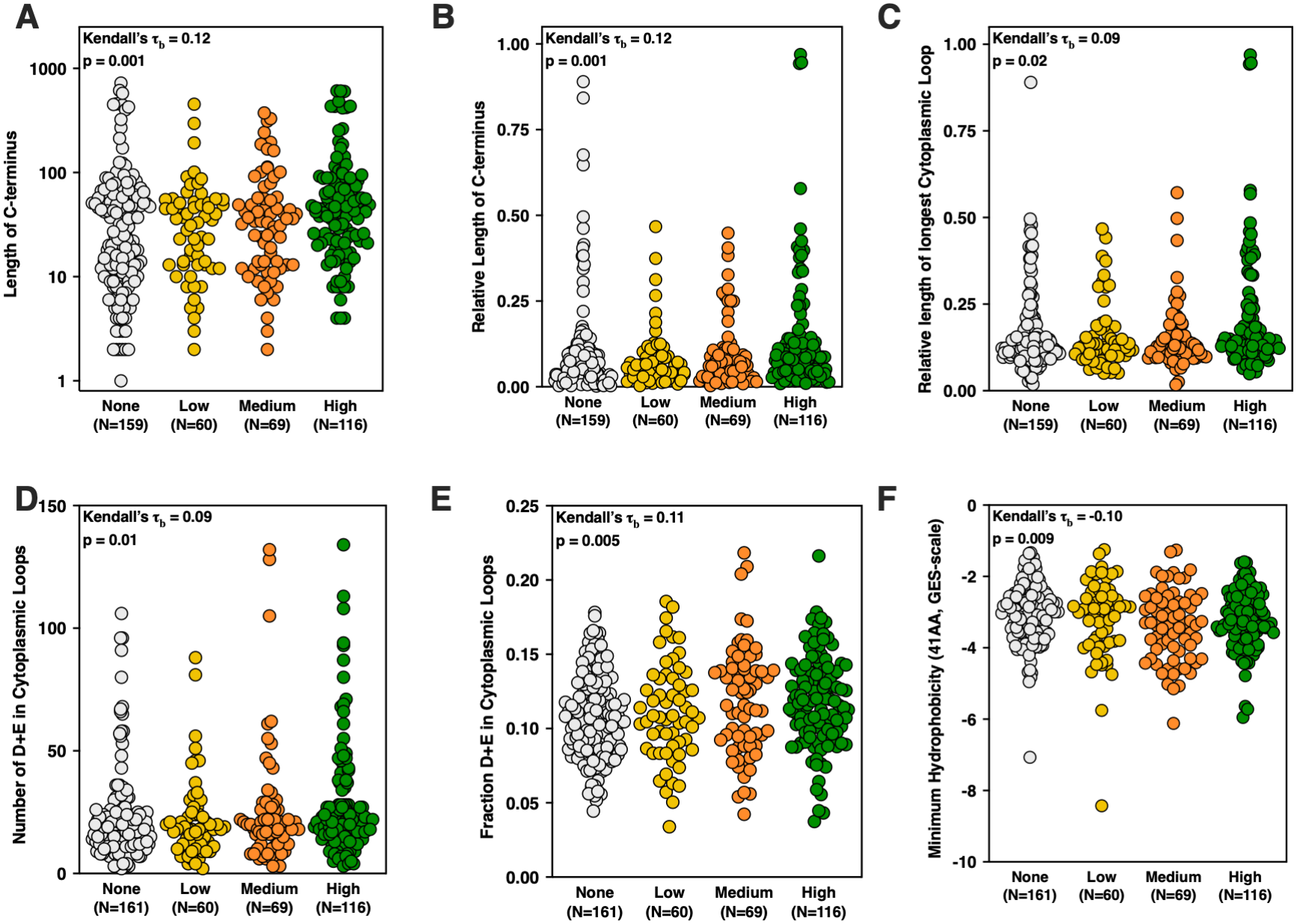
Some IMProve features correlate with SLC expression. Organized by expression class, yield of each solute carrier is correlated with (A) absolute and (B) relative length of the longest cytoplasmic loop, (C) relative and (D) relative length of the C-terminus, (E) fraction of aspartate and glutamate residues in the cytoplasmic loops, and (F) minimum hydrophobicity.

Among the other features we evaluated, an intracellular N- or C-terminus was positively correlated with yield (Fig. 4A&B). We hypothesize this is a consequence of mechanisms for inserting terminal transmembrane helices into the membrane and the availability of this cellular machinery ^46,47^. Consistent with this observation, cellular studies have shown an EGFP tag attached to the C-terminus of an SLC can cause protein mislocalization ^48^. Notably, the number of glycans on each SLC does not correlate with yield (Fig. 4C). Despite this post-translational modification regulating expression of multiple SLCs ^13,49,50^, our results suggest the glycosylation machinery is not a general limit on solute carrier expression. Similarly, the presence of a signal peptide was not correlated with yield (Fig. 4D), contrasting with the importance of this sequence to overexpressing soluble proteins ^51^ and suggesting that other sequence features constrain SLC production. While membrane protein thermostability has varying reported effects on protein expression ^22,38,39,52^, yield in our system does not relate to the SLC’s in cell thermostability (Fig. 4E) ^53^. However, the melting temperatures of all SLCs in this earlier study have a standard deviation of 4 °C, less than the 5-30 °C increase in thermostability for engineered mutations of other membrane proteins ^39,40,54–57^. This indicates that relative stability is unlikely to affect the *in vitro* study of native SLC protein sequences.

**Figure 4.**
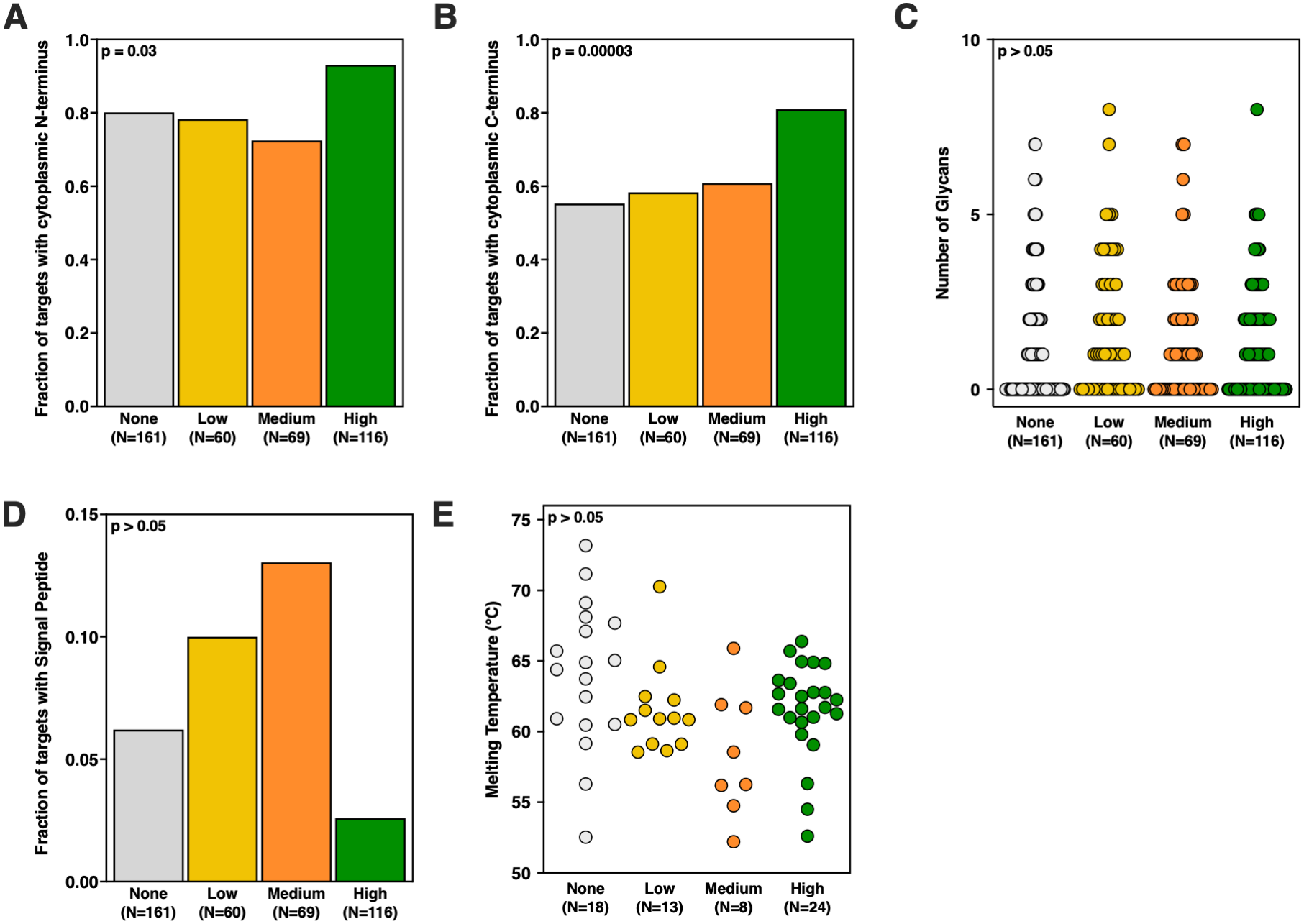
Transporter structural features can correlate with expression. Expression correlates with the location of the (A) N-terminus or (B) C-terminus. Solute carrier yield does not correlate with (C) the number of predicted glycans, (D) the presence of a signal peptide, or (E) the SLC’s thermostability.

### Target specific effects on yield due to protein fold, activity, and localization

Having evaluated the effects of primary sequence features to SLC yield, we next examined how the proteins’ fold and functions affect yield, hypothesizing that protein folding, substrate toxicity, or trafficking to the native organelle might limit protein production. We observed that expression differs significantly for the CPA_AT and NhaA families based on the Pfam ^58^ and structural ^59^ classification, respectively (Fig. 5A&B). However, expression did not correlate with predicted topological knots in the protein fold ^60^. Regarding transport mechanism, we found that sodium-coupled transporters were significantly less expressed than overall (Fig. 5C), while transporters of carbohydrates and derivatives had better yields (Fig. 5D). The few transporters with the assigned mechanism of “symporter; antiporter” had significantly better expression (Fig. 5E). Together, these correlations between substrate and yield suggest that substrate toxicity might affect yield. Finally, we found a direct correlation between the protein fraction located in the plasma membrane and yield (Fig. 6A), while SLC localization to the endoplasmic reticulum or perinuclear region was anti-correlated with yield (Fig. 6B&C).

**Figure 5.**
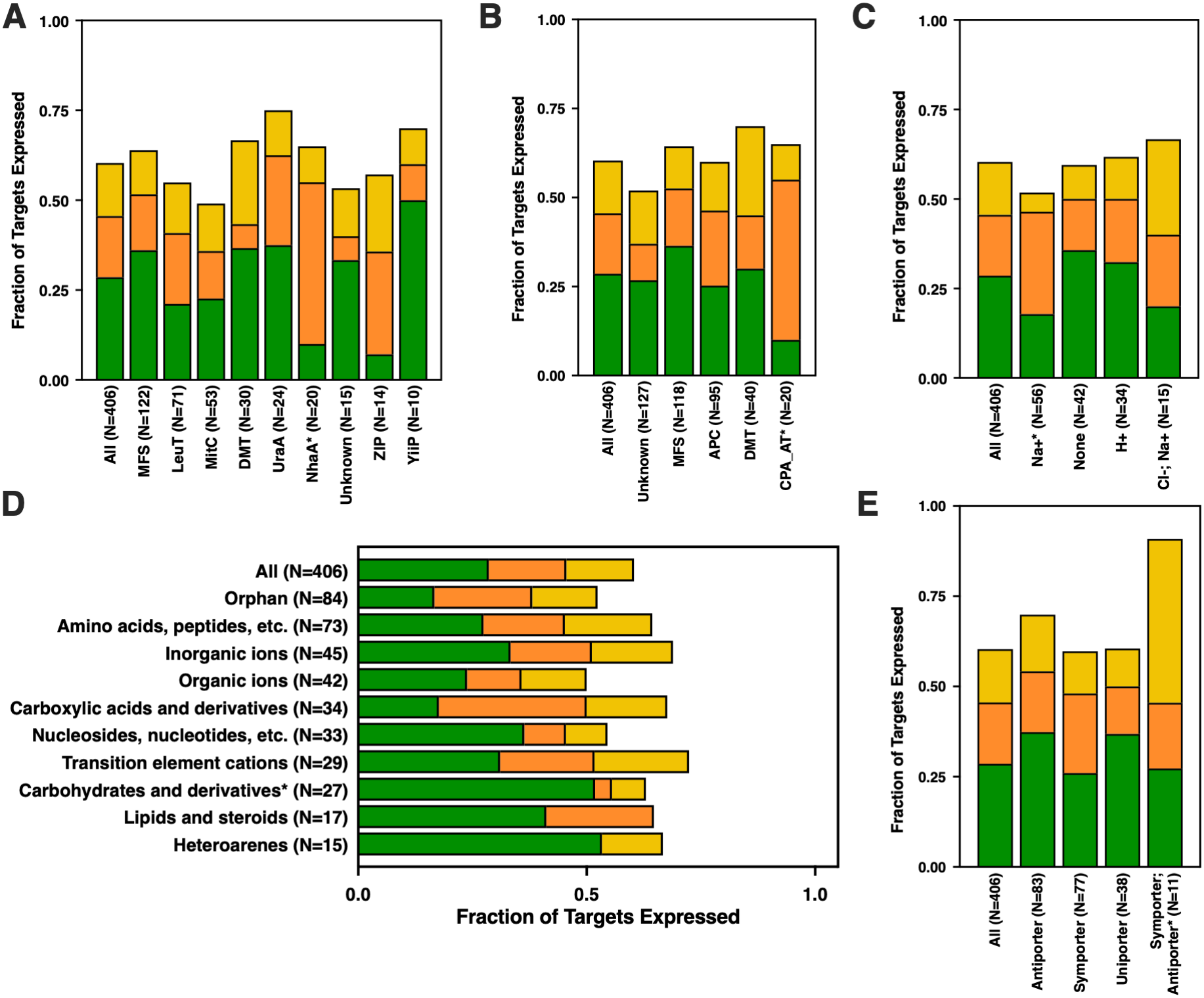
SLC expression correlates with fold and function. Solute carrier expression can correlate with (A) Pfam family, (B) protein fold, (C) coupled ion, (D) substrate class, and (E) transport mechanism.

**Figure 6.**
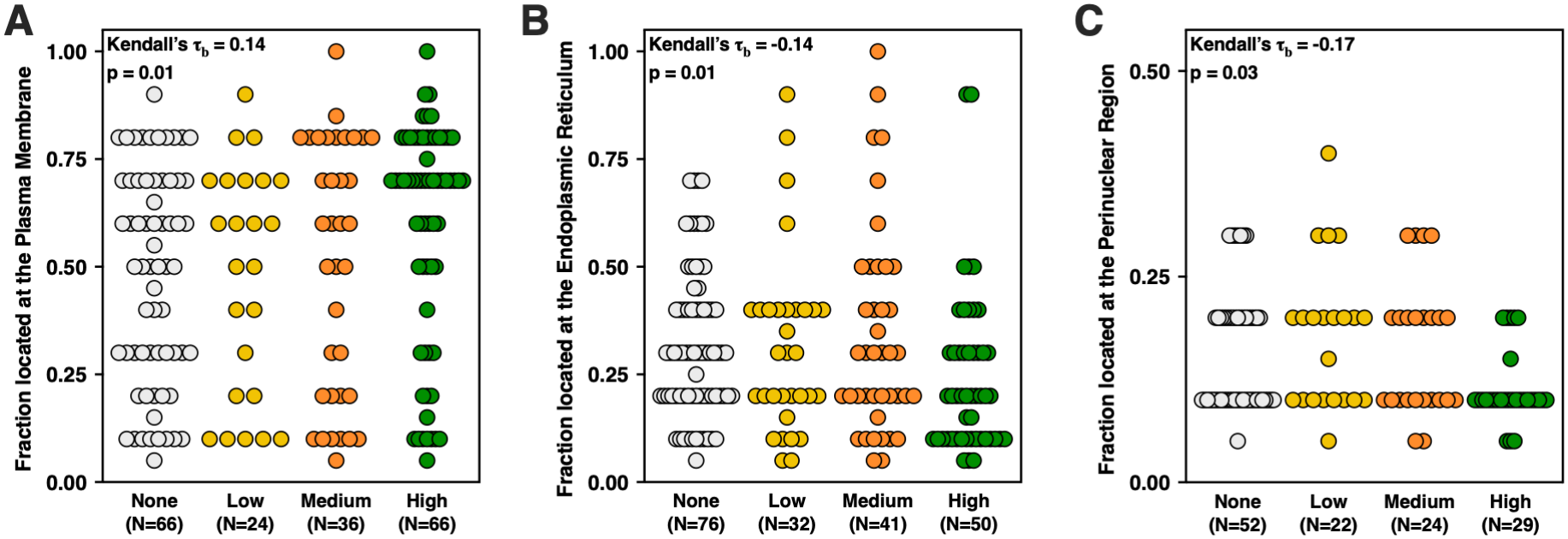
SLC expression correlates with cellular localization. Solute carrier expression correlates with localization on the (A) plasma membrane and is anti-correlated with SLC in the (B) endoplasmic reticulum or (C) perinuclear region.

However, we were aware that some protein folds are specialized to transport particular types of substrates or target specific organelles ^37,61^. Therefore, the effects of transporter fold, substrate, and targeting on protein expression are likely interrelated. We attempted to overcome this challenge using two methods. First, we leveraged the recent landscape generation and clustering of SLCs ^37^, which ultimately led to groups of proteins recognizable by similar substrates and folds. We found that the X-coordinate in this UMAP was anticorrelated with expression (Fig. 7A), though none of the previously identified clusters showed significantly different expression (Fig. 7B). Furthermore, we probed inherent gene toxicity via the growth phenotype of CRISPR-activated SLC genes in K562 cells ^62^, with the absence of a correlation between growth and yield in rich media suggests SLC toxicity does not affect yield (Fig. 7C). However, we cannot exclude that SLC toxicity might be significantly different between these two systems due to differences in cell types, promoters, coding sequences, and the effects of other genes in each overexpression systems.

**Figure 7.**
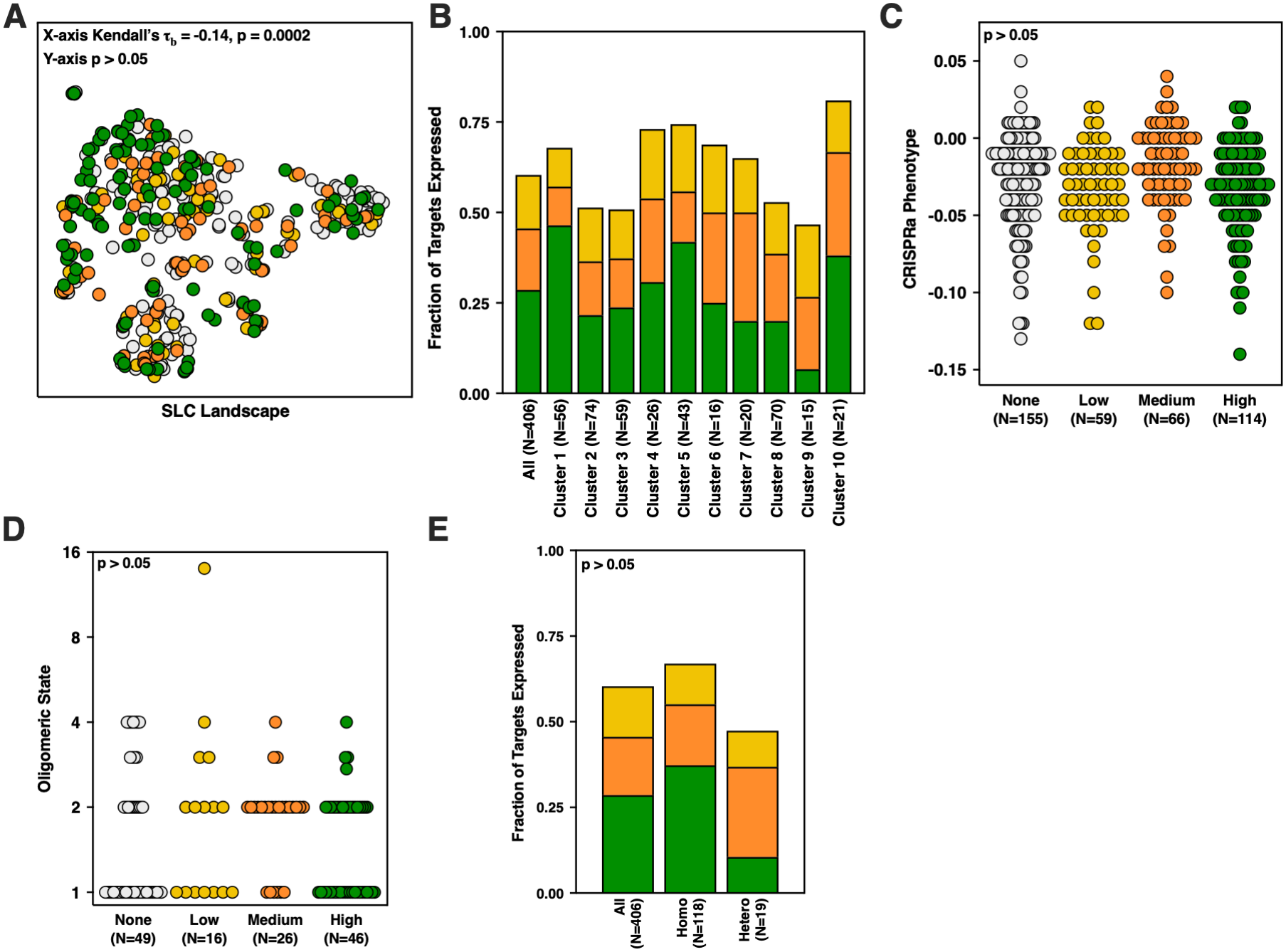
Protein yield correlates with SLC landscape position but not expression phenotype or oligomeric state. A) UMAP landscape of SLCs, colored by expression for each target. B) Expression of each SLC cluster. C) Growth phenotype of cells in rich media after CRISPRa activation of each SLC. D) Oligomeric number and (E) oligomeric state for close homologs of each SLC.

### Homomeric proteins express

When contemplating the process of protein expression, we recognized many SLCs form homomeric and heteromeric complexes. We therefore sought to explore whether assembling oligomeric SLCs would affect protein production, expecting that the simpler assembly of 1-mers would increase yields for these targets. However, we found no correlation between yield and oligomeric state of closely related homologs in the PDB (Fig. 7D).

Similarly, we recognized that our single-gene studies did not co-express any complex partners or SLC chaperones, which might lead to improper protein assembly or trafficking and thereby trigger protein degradation ^63^. This notion is supported by reduced trafficking of SLCs B^0^AT1 and SIT1 to the plasma membrane when not co-expressed with chaperones collectrin or ACE2 ^64,65^. Nevertheless, the elution yields of SLCs that form heterooligomers were not significantly different from the distribution for all transporters (Fig. 7E). While the mechanism for this observation likely varies by target, this suggests some SLCs can be produced independently of their partner protein, or the quantities of endogenously expressed partner proteins in Expi293F cells are sufficient for any necessary complex assembly. However, our results cannot resolve whether the SLC has been mislocalized in the absence of a co-expressed complex partner.

### Cellular and subcellular effects

Finally, we also considered if the host cell might affect SLC expression. Previous studies have shown that protein yield can depend on the cellular system used ^20,32,66,67^. We hypothesized SLCs enriched in immortalized cell lines or in kidney might be better expressed in our HEK293F-based expression platform. However, yield did not correlate with mRNA level in cell lines or kidney tissue, nor with immunohistochemistry staining ^68^ (Fig. 8A-D). However, SLC yield was positively correlated with mRNA levels in HEK293 cells (Fig. 8E). This suggests that changes specific to HEK293 cells underlie their ability to overexpress each target, rather than the kidney-specific lineage or the immortalization process generally.

**Figure 8.**
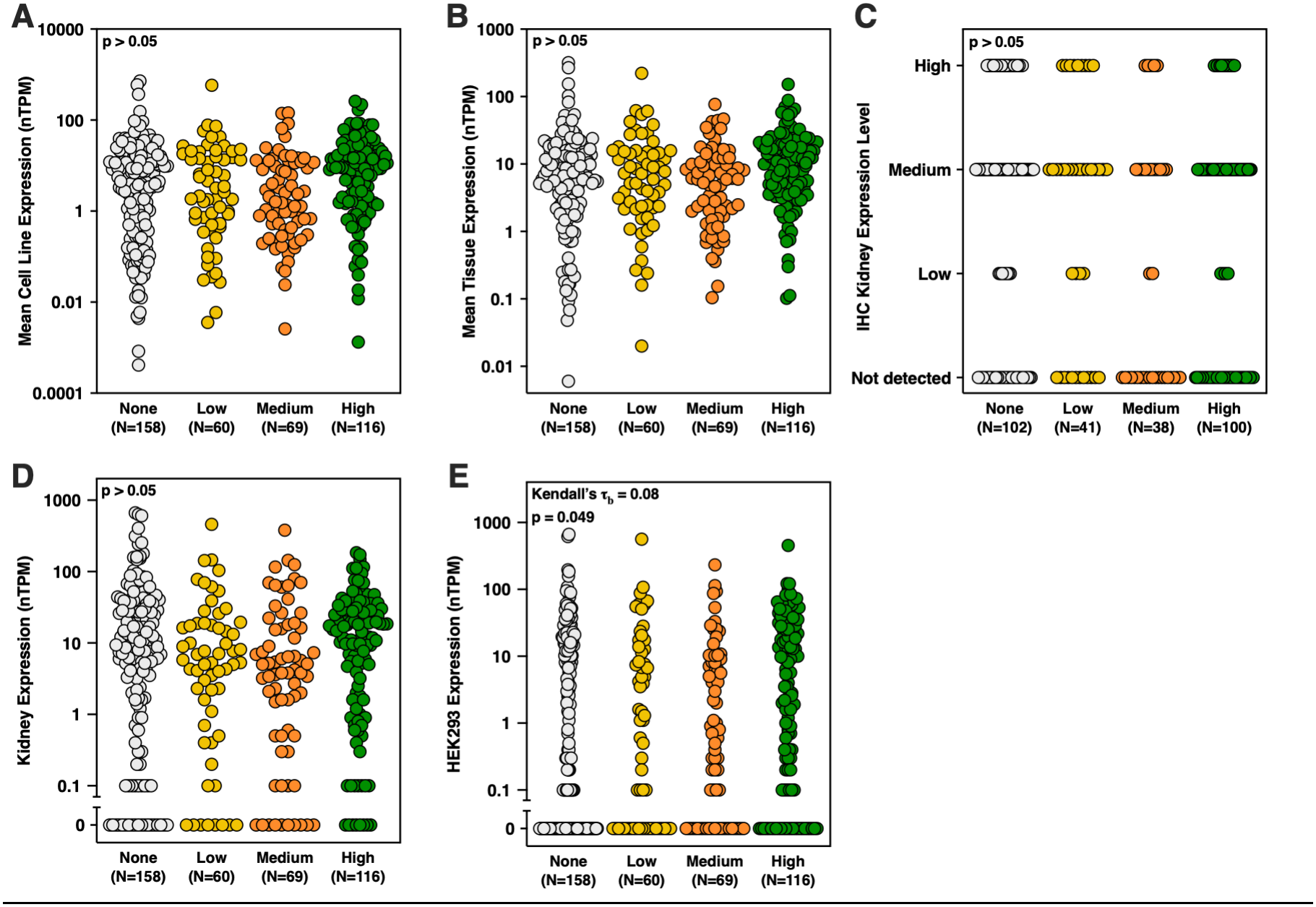
Solute carrier expression relates to expression in the host cell line. Transcriptomics-based expression of each SLC in (A) an average of all cell lines and (B) tissues. Expression of each SLC in the kidney, quantified by (C) immunohistochemistry and (D) transcriptomics. E) Yield of each SLC versus expression of the gene in HEK293 cells by transcriptomics.

## Discussion

By mining results of a systematic expression-purification test for all SLCs, we identified 24 SLC features that appear to affect yield. These include primary-sequence features that could be optimized when selecting orthologs or designing constructs for study. Furthermore, the strong correlation between target yield and previous studies of the target suggests new purification systems might be needed to enable novel targets. Finally, the correlation between target yield and expression in HEK293 cells suggests that protein production can likely be optimized through careful host selection. Ultimately, these findings can guide selection and optimization of membrane protein targets and expression systems for large-scale protein production.

While our testing of the Solute Carrier superfamily is nearly exhaustive, we recognize some significant caveats in our analysis. First, the generalizability of our observations to other membrane protein families is unclear due to the dataset’s limited sequence space. Similarly, we have employed the BacMam system with the CMV promoter and C-terminal EGFP, TwinStrep, 10xHis tag for consistency throughout this study, while different tag locations or designs are known to affect protein expression, localization, and degradation ^42,69,70^ and alternative promoters might mitigate SLC toxicity ^71^. Furthermore, we evaluated expression under relatively standard cell culture conditions, without testing the effects of expression temperature or the HDAC inhibitor sodium butyrate ^20^. Finally, many IMProve and Resolute Knowledgebase features did not correlate with SLC yield (Figs. S1-S5) ^34,37^. This may indicate these factors do not limit expression of human SLCs, despite apparent roles for some in bacterial membrane protein expression, or that our small dataset is insufficiently sensitive to detect weakly correlated sequence features.

Notably, among the structurally characterized SLC in the Protein Data Bank are many proteins that scored as “None” in our expression trial. This might reflect expert knowledge applied to the purification of those proteins, including specific optimizations of the target construct ^20,21,38,40,72,73^, or the purification conditions ^19,74^. Nevertheless, SLCs with appreciable yields via our method include many proteins associated with disease or targeted by small molecules (Fig. 2D&E). This indicates that our method can enable these targets for biochemical study, including *in vitro* characterization ^75^, structural analysis, and binder generation ^1^.

## Methods

### Cloning and expression

Synthesized genes for the human SLC were codon-optimized, cloned into a BacMam expression vector, expressed on a 3 mL scale, and purified as previously described^35^. Briefly, 300 µL of P1 virus was used to transduce 3 mL of Expi293F cells at 2 × 10^6^ cells/mL, supplemented with 5 mM sodium butyrate, and protein was expressed for 72 hr at 30 °C with 8% CO2. With all subsequent steps performed on ice or at 4 °C, cells were pelleted by centrifugation, lysed by sonication in lysis buffer (50 mM HEPES-NaOH, pH 7.5, 250 mM NaCl, 5% glycerol, EDTA-free protease inhibitor), and the protein solubilized by adding 1.1% DDM and 0.11% CHS. SLC was immobilized by batch binding to Strep-Tactin XT resin, beads washed in 50 mM HEPES-NaOH, pH 7.5, 250 mM NaCl, 5% glycerol, 0.03% DDM/0.003% CHS, and eluted in 50 mM HEPES-NaOH, pH 7.5, 250 mM NaCl, 5% glycerol, 0.03% DDM/0.003% CHS, 100 mM D-Biotin. Coomassie-stained SDS-PAGE was used to evaluate 15 µL of the eluted sample for protein expression. All constructs and experimental results were recorded and retrieved from the Scarab laboratory information management system (MolSoft LLC).

### Homologous structure retrieval

Structures of close homologs were retrieved via a BLAST search of experimentally determined structures in the PDB. The oligomeric state of each protein structure was retrieved from the PDB and then manually reviewed. The oligomeric number was calculated as the average of observed oligomers, while the homooligomer or heterooligomer assignment was taken as the most common structurally determined oligomer.

### Annotated SLC features

The number of transmembrane helices and glycosylation sites was extracted from the Uniprot entry for each SLC ^76^. Additional protein features for each target, including protein localization, substrate, targeted compounds, and transport mechanism, were added from the Resolute Knowledgebase ^37^ and Meixner et al.^61^. SLC thermostability data was collected from studies of cell surface thermal proteome profiling under the control condition ^53^.

### SLC primary sequence features

Primary sequence features were then calculated using a custom Python script, including reimplementing features identified by the IMProve analysis ^34^. Transmembrane helices, signal peptides, and topology were predicted from the primary sequence of each SLC with TMbed ^77^. Disordered regions were identified using RONN ^78^ and DISEMBL ^79^ algorithms, and the ΔG of ER membrane insertion was calculated as previously described ^80^.

### Cellular SLC expression features

Cell line and tissue expression of each SLC were extracted from the Resolute Knowledgebase ^37^, while target expression in kidney and HEK293 cells by RNAseq and immunohistochemistry was retrieved from the Protein Atlas ^68^. The phenotypic effects of increased SLC expression on cell growth were retrieved from the CRISPRa screen of K562 cells in RPMI with FBS ^62^.

### Data retrieval and statistical analysis

All features were calculated and annotated using custom Python scripts and the BioPython ^81^ and SciPy ^82^ libraries. Figures were made in Prism (GraphPad) or Seaborn ^83^.

For semi-quantitative protein expression analysis, the empirical yield scores of High, Medium, Low, and None were converted to numerical values of 5, 3, 1, and 0, respectively. Correlations with expression yield were calculated using Kendall’s tau-b test when the compared feature was quantitative or ordinal. Boolean features were analyzed for correlation with yield using the Mann-Whitney U test. For all categorical variables, individual categories were compared against the expression of all SLCs using the Fisher Exact test and only sets with greater than 10 SLCs were considered for significance.

## Data and material availability

Codon-optimized solute carrier genes are available from AddGene (https://www.addgene.org/depositor-collections/re-solute/). The raw expression data and scripts for feature annotation are available on GitHub (https://github.com/DavidBSauer/SLC_expression_purification).

## Acknowledgements

We thank Jon Elkins for helpful conversations during the preparation of this manuscript. The pHTBV plasmid was kindly provided by Prof. Frederick Boyce (Harvard). This work was performed by the RESOLUTE (https://re-solute.eu/) consortium. RESOLUTE has received funding from the Innovative Medicines Initiative 2 Joint Undertaking under grant agreement No 777372. This joint undertaking receives support from the European Union’s Horizon 2020 Research and Innovation Program and the EFPIA. This article reflects only the authors’ views and neither IMI nor the European Union and EFPIA are responsible for any use that may be made of the information contained therein. D.B.S. and G.C. were supported by the Innovative Medicines Initiative 2 Joint Undertaking (JU) under grant agreement No 875510. The JU receives support from the European Union’s Horizon 2020 research and innovation program and EFPIA and Ontario Institute for Cancer Research, Royal Institution for the Advancement of Learning McGill University, Kungliga Tekniska Hoegskolan, and Diamond Light Source Limited.

## Author contributions

A.I.P. designed the codon-optimized solute carrier genes. L.S., A.S., T.B., A.F-C., P.A., D.W., E.P.W., A.E., G.M., N.K.S., S.M.M.M., R.C., A.B., H.L., S.R., and G.C. conducted the SLC expression and purification trials. D.B.S. analyzed the data. L.M.F. and B.D.M. managed the laboratory information management system. D.B.S. wrote the manuscript. All authors discussed and revised the manuscript. B.D.M., E.P.C., N.B.B., K.D., A.I.P., G.S.F., and D.B.S. supervised the project.

