## Supplementary Figures for "Insights into the production of human Solute Carrier (SLC) proteins through a systematic expression and purification screen"

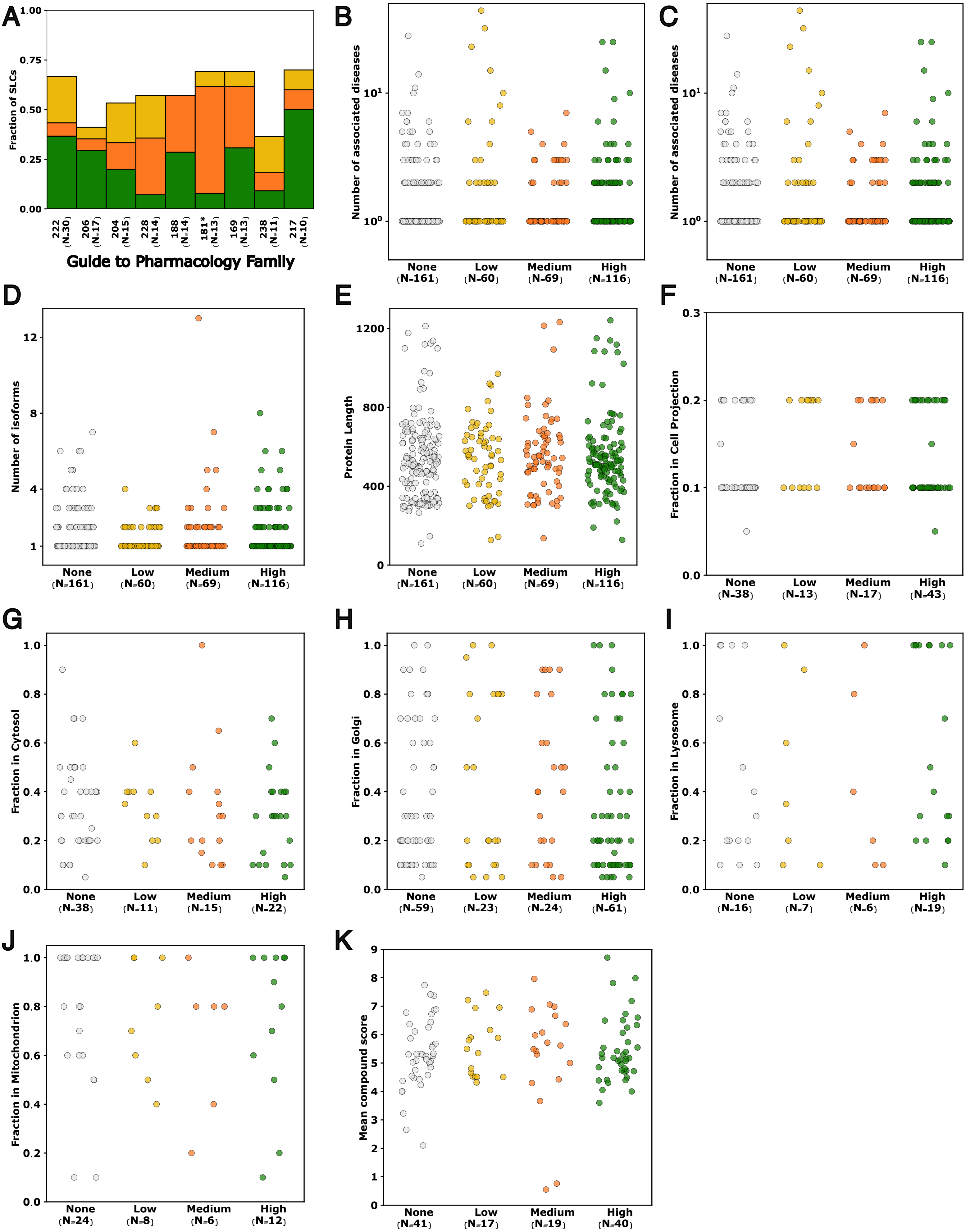


**Figure S1. SLC yield versus features Resolute Knowledge Base or Meixner et al. (2020).**

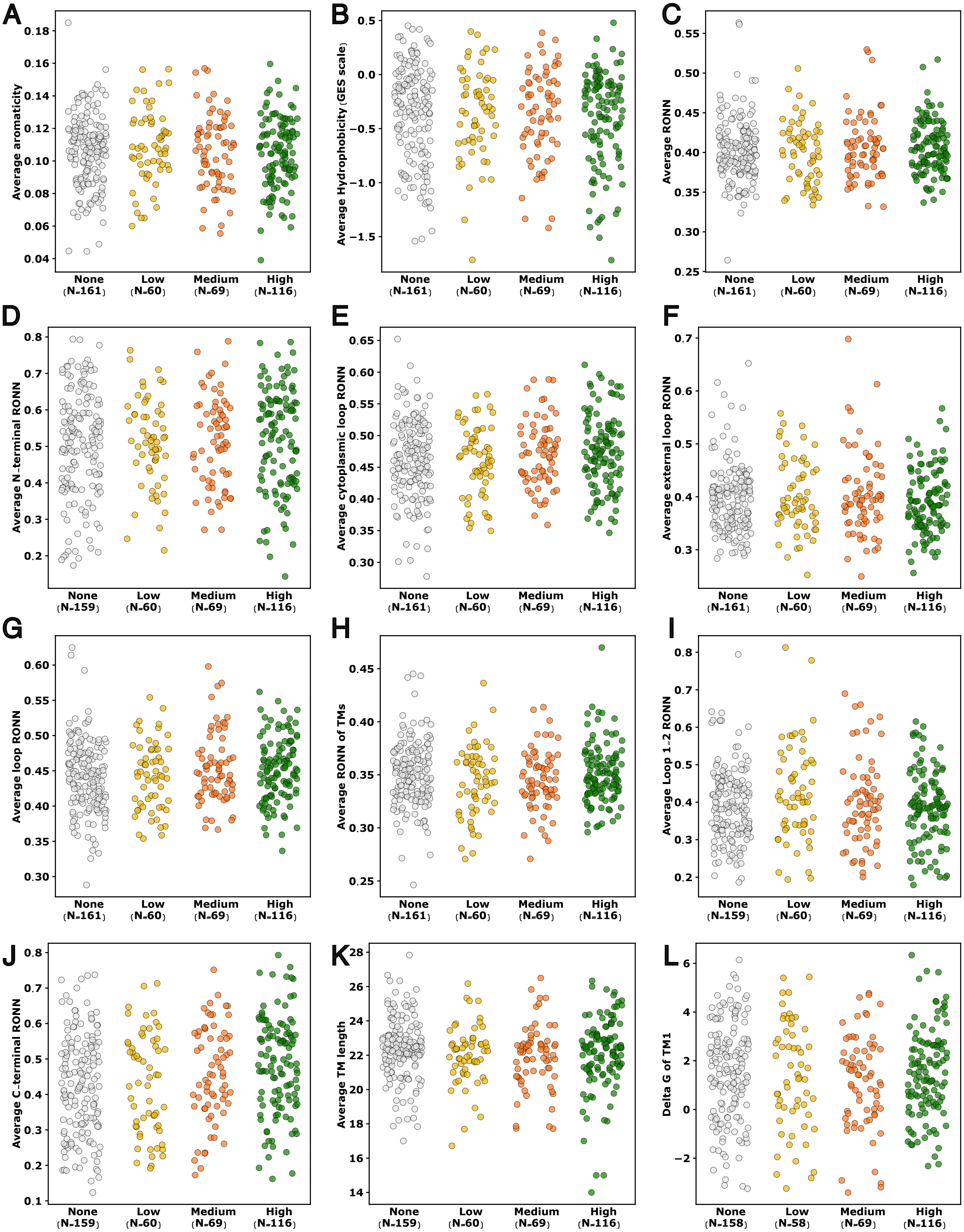


**Figure S2. Additional IMProve features versus SLC yield.**

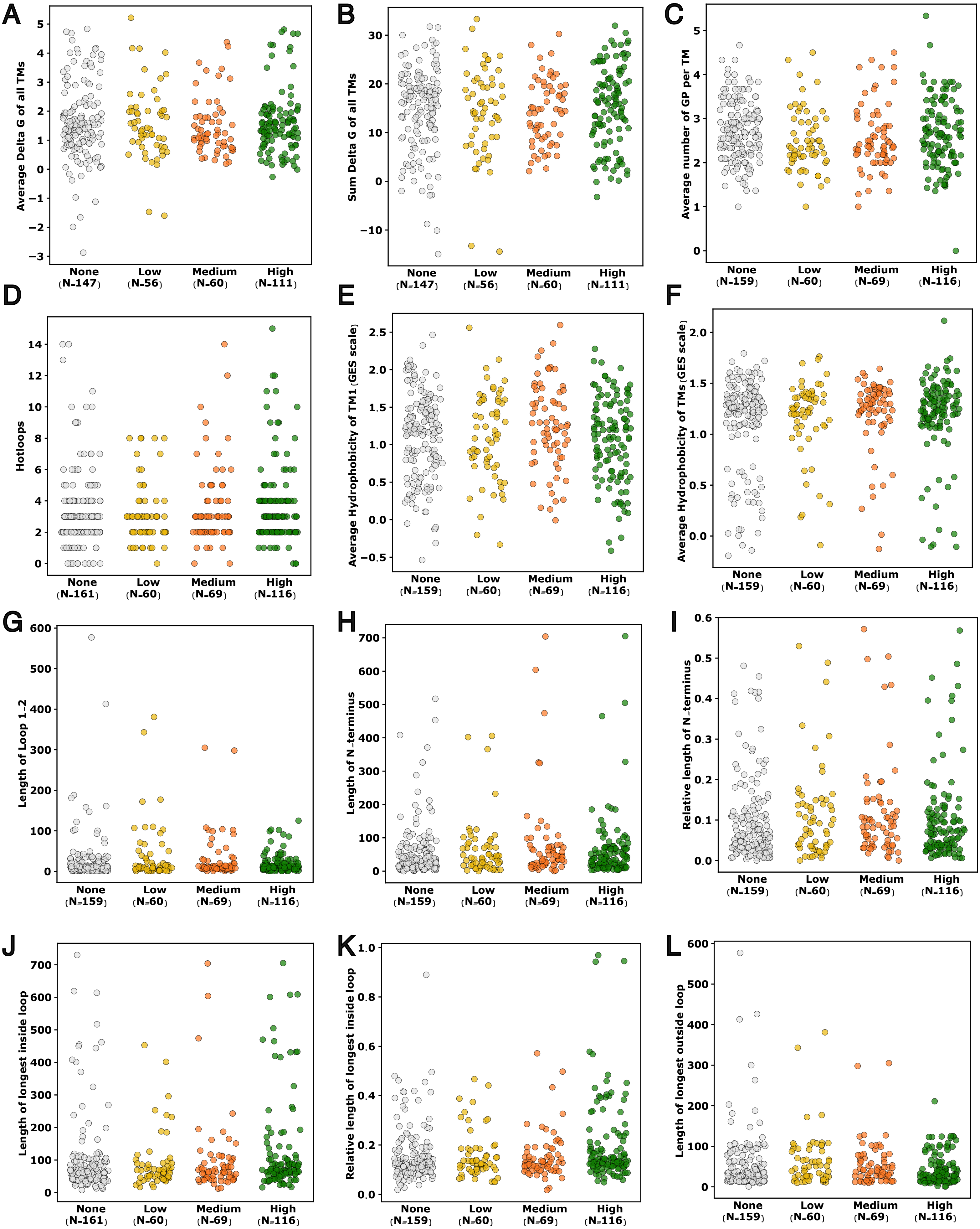


**Figure S3. Additional IMProve features versus SLC yield.**

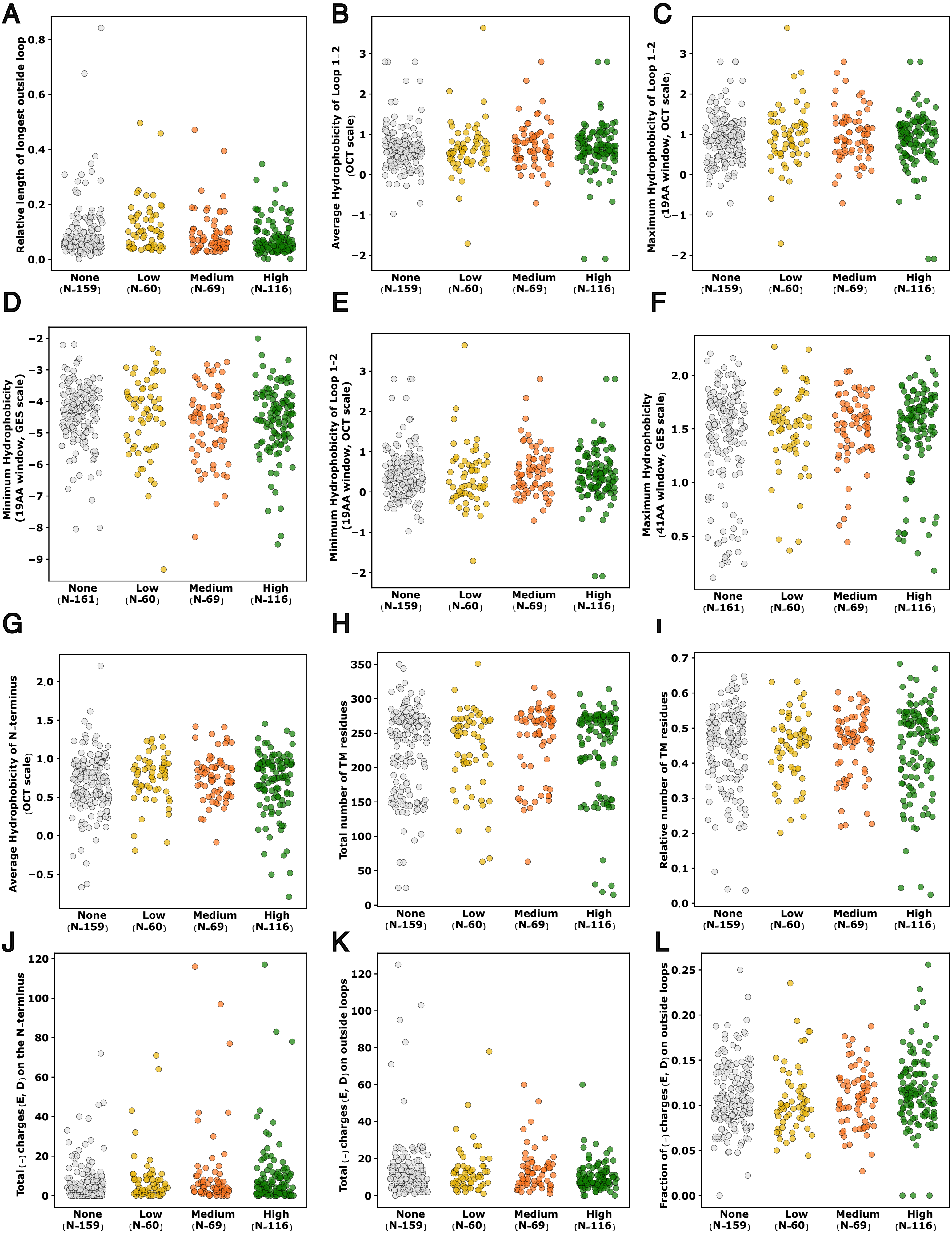


**Figure S4. Additional IMProve features versus SLC yield.**

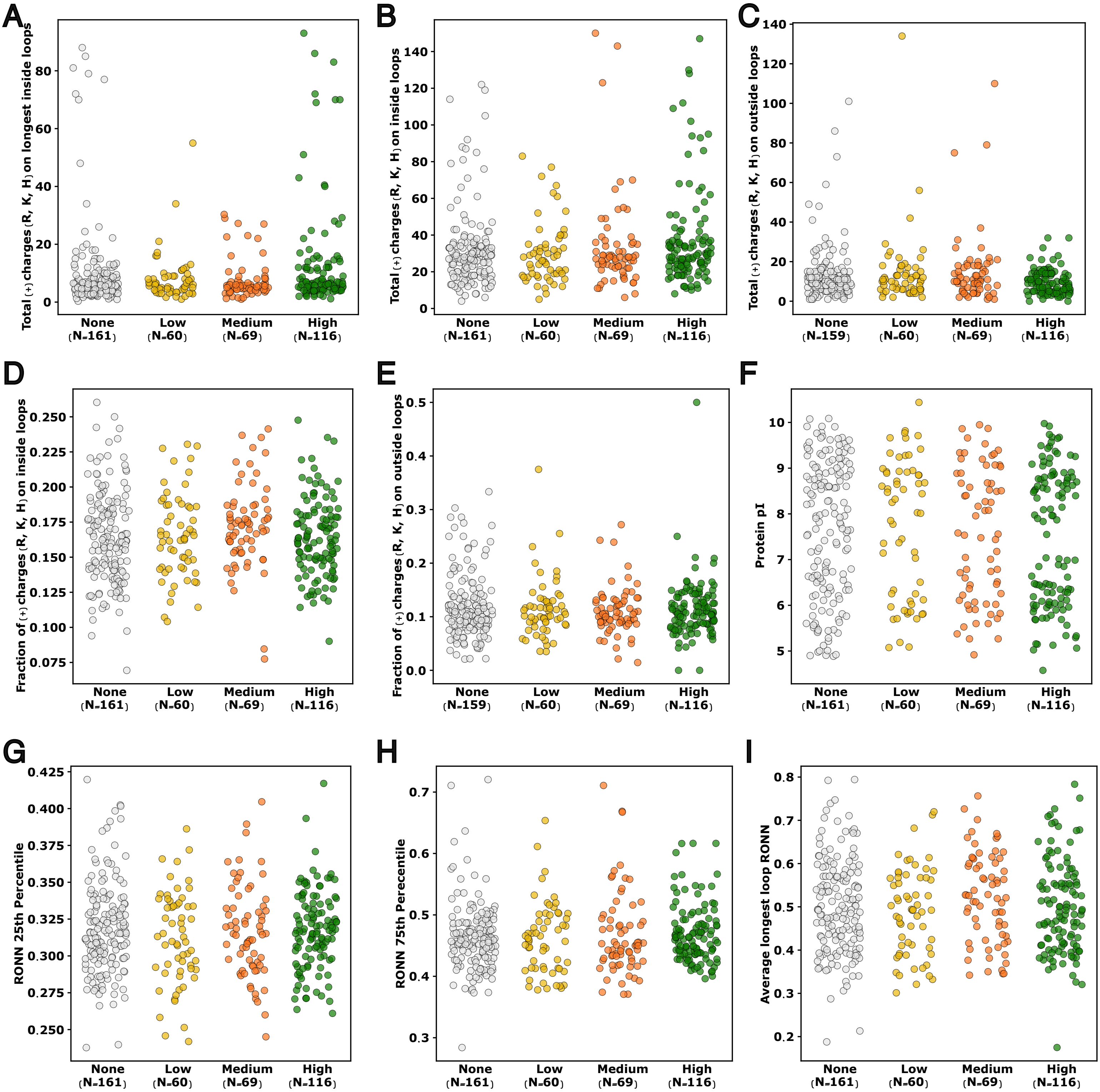


**Figure S5. Additional IMProve features versus SLC yield.**
